# Conformal Guarantees for RNA Secondary Structure Prediction Break Under Family-Level Distribution Shift

**DOI:** 10.64898/2026.12.18.775410

**Authors:** Binh Duy Doan

## Abstract

Base-pair probabilities from RNA secondary structure predictors are often used as confidence scores, but they do not say how many true pairs a set of high-probability pairs will miss. Conformal risk control (CRC) can bound this miss rate for any predictor, provided that calibration and test sequences are exchangeable. We tested whether this bound survives the shift to RNA families not seen during calibration. We applied CRC to base-pair probabilities from RNAfold and MXfold2 and controlled the per-sequence false negative rate (FNR). On ArchiveII, after removing sequences with at least 80% identity to MXfold2’s training data, CRC met the target under random splits. When whole families were held out, four of the six well-sampled families exceeded the target at *α* = 0.1 for both predictors, with FNR up to 0.305 (tmRNA). Without the homology filter part of this failure was hidden, and a looser *α* did not remove it. On bpRNA-new (4965 sequences from 486 newer Rfam families), thresholds calibrated on ArchiveII failed in 16 of 43 well-sampled families for MXfold2 and in 7 for RNAfold, and MXfold2 also exceeded *α* on average. Calibrating separately within strata of sequence length and pairing entropy reduced the excess FNR, by about half at equal set size on ArchiveII, but did not restore the guarantee for every family, and it cannot correct families such as SRP RNA in which the model is confidently wrong. Conformal guarantees for base-pair sets should be reported per family and treated as nominal for RNAs outside the calibration families.

## I. Introduction

**F**OR most non-coding RNAs, the secondary structure is predicted rather than determined experimentally. Thermodynamic methods compute the partition function over nested structures under a nearest-neighbour energy model and return base-pair probabilities [1], [2]. Deep learning methods report higher accuracy on standard benchmarks [3]–[6], but much of this advantage disappears on RNA families absent from training. This has led to family-aware benchmarks and to a reassessment of how such models are evaluated [7]–[10].

A single predicted structure is rarely enough in practice. A researcher who plans mutagenesis or chemical probing needs to know which pairs can be trusted. Base-pair probabilities are the usual answer, but a probability threshold gives no statement about how many true pairs will be left out. Conformal prediction gives statements of this kind for any trained model, assuming only that calibration and test data are exchangeable [11], [12]. Conformal risk control (CRC) extends the idea from coverage of a single label to bounded, monotone losses over sets [13], and the fraction of true pairs missed by a base-pair set is such a loss.

Exchangeability is the weak point. A new RNA usually belongs to a family that is rare or absent in any calibration set, so the assumption fails in the very situation where a guarantee would be useful. Evaluation data may also share homologues with the predictor’s training data. This kind of leakage is known to inflate accuracy [8], and it could equally make the predictor look more reliable than it is. We are not aware of any measurement of how much a conformal guarantee loses under either effect.

We applied CRC to RNAfold and MXfold2 and evaluated it on held-out families of ArchiveII and on bpRNA-new. Our contributions are as follows.

- We formulate base-pair set prediction as CRC with a per-sequence false negative rate, taking the sequence as the unit of exchangeability. To our knowledge, conformal methods have not been applied to RNA secondary structure before.
- The guarantee holds under random splits but fails in four of six held-out ArchiveII families for both predictors, and in 16–37% of 43 newer Rfam families of bpRNA-new. The failures are nested: every family that defeats RNAfold also defeats MXfold2.
- Homology between evaluation and training data hides part of the failure, so leakage affects reliability as well as accuracy.
- Calibrating within strata of length and pairing entropy (Mondrian CRC) about halves the excess miss rate at equal set size when calibration and test data come from different sources, but helps less within one dataset and cannot correct families in which the model is confidently wrong.

Code, filtered sequence lists and stored probability matrices are released with the paper.

## II. Related Work

### Generalisation of RNA secondary structure predictors

Deep learning predictors trained and tested on random splits of curated datasets reported large gains over thermodynamic methods [3], [6]. Family-aware evaluations showed that much of this gain disappears on families unseen in training [8], [9], and recent reviews and benchmarks now recommend family-level splits and homology filtering [7], [10]. These studies concern accuracy. Whether the models’ confidence remains reliable under the same shift has received much less attention.

### Confidence of predicted base pairs

Pairs with high partition-function probability are more often correct [14], and uncertainty in the nearest-neighbour parameters propagates to the predictions [15]. Deep models also output pair scores, and some model structural ensembles explicitly [16], but how scores are turned into probabilities depends on the post-processing step [17]. Whether either kind of score is calibrated, and whether its meaning survives a change of family, is rarely tested.

### Conformal prediction under shift

Split conformal prediction and CRC guarantee marginal coverage or risk under exchangeability [11]–[13]. Mondrian conformal prediction calibrates separately within groups [12], and weighted conformal prediction corrects for known covariate shift [18]. Neither is guaranteed under the family-level shift studied here, where the relation between scores and errors also changes. In structural biology, conformal methods have recently been combined with evidential learning for protein structure under distribution shift [19].

## III. Methods

### A. Base-Pair Sets and Conformal Risk Control

For a sequence *x* of length *L* with predicted probabilities 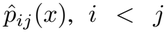, and reference pair set *Y* , we define the prediction set at threshold *τ* as

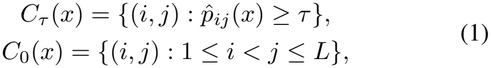

where *τ* = 0 denotes the trivial set of all possible pairs. The loss of a sequence is its false negative rate,

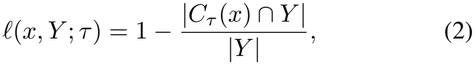

which lies in [0, 1] and is non-decreasing in *τ*. The unit of exchangeability is the sequence, not the base pair, because pairs within a sequence are strongly dependent. Given *n* calibration sequences with empirical risk 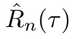, CRC [13] selects

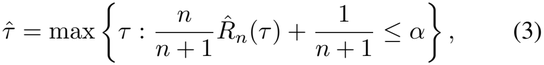

which guarantees 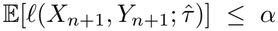 for a new sequence exchangeable with the calibration set. We searched *τ* over {0} and 2000 evenly spaced values in [10^−4^, 1]. If no positive *τ* satisfies the condition, the procedure returns the trivial set; we report how often this happens.

### B. Difficulty-Stratified (Mondrian) CRC

Under family shift, a single threshold may be too lenient for hard sequences. We therefore partitioned calibration sequences into strata by a difficulty score that is available for any new sequence, and calibrated a separate threshold per stratum [12]. We used two scores: sequence length *L* and the mean pairing entropy

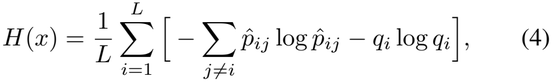

where 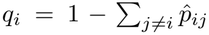 is the probability that base *i* is unpaired. Strata were defined by tertiles of the score on the calibration set (*K* = 3), or by the 3 *×* 3 product of length and entropy tertiles. Test sequences were assigned to strata by the same cut points. The number of strata was fixed before any evaluation and was not tuned on held-out families.

### C. Decomposing Under-Coverage

Pairs that the base model reports with probability below its output floor can be covered only by the trivial set. We call their fraction the *irreducible miss* and count it only for sequences that receive a non-trivial set. The remainder of the realized false negative rate is attributed to miscalibration of the threshold under shift.

## IV. Experimental Setup

### A. Datasets

*ArchiveII:* We used ArchiveII [20] as distributed by the MultiMolecule project (`multimolecule/archiveii`) [21]: 3975 sequences with reference structures and family labels. After conversion of T to U, parsing of all bracket types and removal of 25 sequences longer than 1000 nt, 3950 sequences from 10 families remained. All reference pairs are canonical; 3.7% belong to pseudoknot layers, concentrated in tmRNA (22.8%). *Removal of training-set homologues:* By default, MXfold2 uses parameters trained on TrainSetA and TrainSetB [3], [22], which we obtained from the MXfold2 data archive (Zenodo 4430150; 3166 and 1094 sequences) [23]. We ran CD-HIT-EST-2D [24] (`-c 0.8 -n 5 -r 0`) and discarded every ArchiveII sequence with ≥ 80% identity to any training sequence. This removed 1815 sequences (46%) and left 2135 (Table S1); one sequence without target pairs was excluded, leaving 2134 for analysis. Six families retained at least 30 sequences (5S rRNA 911, tRNA 362, SRP RNA 329, RNase P RNA 260, tmRNA 161, group I intron 61); the other four are reported for completeness but excluded from aggregate statistics.

*bpRNA-new (external test set):* bpRNA-new was constructed by the MXfold2 authors from Rfam 14.2 families added after the release on which their bpRNA-1m-based training data are built; sequences longer than 500 nt were removed and redundancy was reduced with CD-HIT-EST at 80% identity [3]. We used the 5401 sequences of the distributed version (`bpRNAnew.nr500.canonicals`) [23], whose reference structures contain only canonical, nested pairs (median length 92 nt, maximum 489 nt). The same CD-HIT filter against TrainSetA/B removed only 34 sequences, leaving 5367; only 12 of these had ≥ 80% identity to the filtered ArchiveII set. Sequence names encode Rfam region coordinates, which we matched to the Rfam 14.2 `full_region` table (14.10 for 28 regions) to assign families to 4965 sequences (92.5%); the remaining 402 were used only in overall statistics. The 4965 sequences span 486 families, of which 43 have at least 30 sequences and 104 at least 10. Twelve of the families (189 sequences) belong to seven Rfam clans, which group families of common evolutionary origin.

*Targets:* The *full* target contains all reference pairs. The *pseudoknot-free* target keeps only canonical pairs in the outermost bracket layer, i.e., the pairs that nested-structure predictors can represent. ArchiveII results for this target are given in the Supplementary Material; because bpRNA-new references contain only such pairs, ArchiveII calibration for the external test uses the pseudoknot-free target so that the loss is defined identically on both sides (results with the full target are similar; Table S6).

### B. Base Predictors

*RNAfold:* McCaskill base-pair probabilities [1] from the ViennaRNA Python bindings, version 2.8.0 [2], with default parameters at 37 °C; pairs with *p* ≥ 10^−4^ were stored.

*MXfold2:* version 1.0.0 [3] with the bundled TrainSetAB parameters and the `--bpp` option. MXfold2 reports only pairs with *p* ≥ 0.01, which we verified on all 3950 ArchiveII sequences; missing pairs were assigned *p* = 0. Our main analysis uses each tool’s native floor; a common floor of 0.01 is a sensitivity analysis (Table S4). The same floors held on bpRNA-new. As a check of the pipeline, MXfold2’s own maximum-score structures reached a pooled F1 of 0.627 on a random sample of 1000 bpRNA-new sequences, matching the 0.628 reported by its authors [3]; F1 of thresholded MXfold2 probabilities peaked at *p* ≥ 0.2–0.3 rather than 0.5, consistent with the underconfidence reported in Section V-A.

### C. Evaluation Protocols

*Exchangeable splits (validity check):* random equal calibration and test halves, 200 repetitions.

*Leave-one-family-out (LOFO):* each ArchiveII family in turn served as the test set. In each of 200 repetitions (100 for the method comparison), the calibration set was a random half of all sequences from the other families, and the test family was resampled with replacement, so that intervals reflect both calibration variability and the finite size of the test family.

*Cross-dataset (ArchiveII → bpRNA-new):* in each of 200 repetitions, thresholds were calibrated on a random half of the filtered ArchiveII sequences and applied to bpRNA-new; every family and the whole set were resampled with replacement. This mimics the intended use: a curated reference set for calibration, and new RNAs from families it does not contain. *Leave-one-family-out within bpRNA-new:* for each family with *n* ≥ 10, thresholds were calibrated on a random half of the sequences from all bpRNA-new families outside the test family’s Rfam clan (or outside the family itself if it belongs to no clan), in 50 repetitions.

*Exchangeable split within bpRNA-new:* as for ArchiveII, to check validity.

We evaluated *α* ∈ {0.05, 0.10, 0.20} and, for the method comparison, *α* ∈ {0.10, 0.15, 0.20, 0.25, 0.30}.

### D. Metrics

For each test family we report the realized FNR (mean over repetitions, 2.5–97.5 percentile interval); a family *violates* the guarantee when the lower end of this interval exceeds *α*. Set size is the median number of candidate pairs per reference pair, and the trivial share is the fraction of test sequences given the trivial set. Over families with *n* ≥ 30 (and *n* ≥ 10 for bpRNA-new as a sensitivity analysis) we report the number of violating families, the mean coverage excess 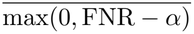, and the largest family-level FNR. Calibration was assessed with the expected calibration error (ECE, 15 equal-width bins) over all reported pairs, overall and restricted to *p* ≥ 0.1. Association between difficulty and error was measured by the Spearman correlation between each score and the per-sequence FNR at the CRC threshold for *α* = 0.1.

## V. Results

### A. CRC Is Valid Under Exchangeability, Although the Probabilities Are Miscalibrated

Under random splits, realized FNR stayed at or below *α* for both models (*α* = 0.10: 0.099 for MXfold2, 0.097 for RNAfold; *α* = 0.20: 0.199 and 0.200). At *α* = 0.05, RNAfold received the trivial set in 23.5% of repetitions and MXfold2 in 2.0%. The probabilities themselves were miscalibrated in opposite directions: RNAfold was overconfident (pairs at *p ≈* 0.8 correct about 45% of the time) and MXfold2 underconfident (about 65% correct at *p ≈* 0.5). Restricted to *p* ≥ 0.1, the ECE was 0.182 for RNAfold and 0.079 for MXfold2 (Fig. S1). CRC does not require calibrated scores, but, as shown next, the miscalibration is not stable across families.

### B. The Guarantee Breaks in Most Held-Out Families

Under LOFO at *α* = 0.1, the full 95% interval of realized FNR lay above *α* in four of the six families with *n* ≥ 30 for both models—SRP RNA, RNase P RNA, tmRNA and group I introns (Fig. 1, Table I). The largest violation was tmRNA: FNR 0.305 [0.286, 0.325] for MXfold2 and 0.261 [0.234, 0.293] for RNAfold. 5S rRNA and tRNA were over-covered (FNR 0.008–0.027), so the average over families masks systematic under-coverage of harder families. About half of the excess was attributable to the irreducible miss and the remainder to miscalibration under shift (e.g., MXfold2 on RNase P: 0.099 irreducible + 0.097 shift; RNAfold: 0.076 + 0.078).

**Fig. 1.**
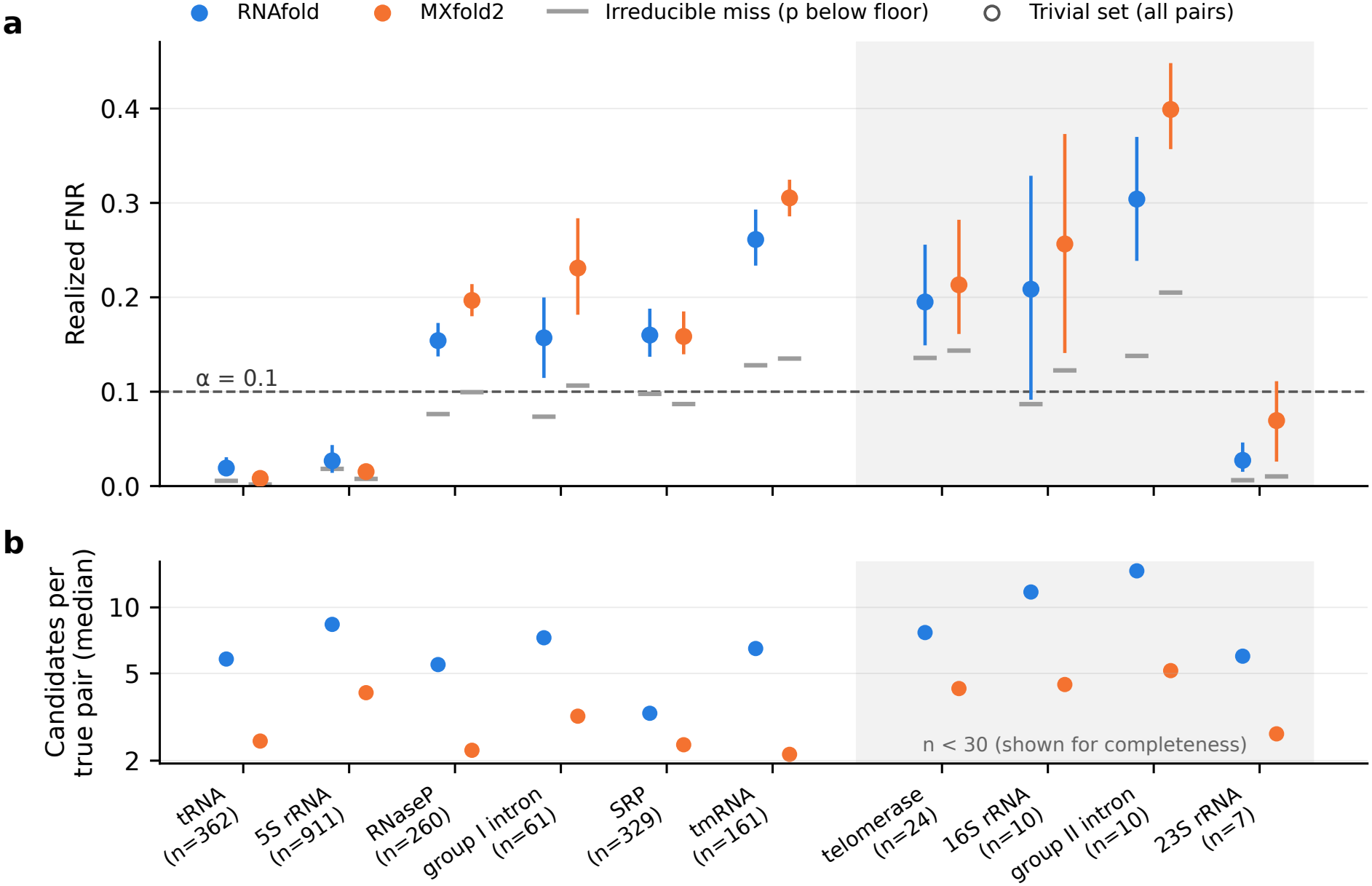
Coverage of CRC under leave-one-family-out evaluation (*α* = 0.1, full target, ArchiveII after removal of training homologues). (a) Realized FNR per held-out family; points are means over 200 resamples and bars are 95% intervals. Grey ticks mark the irreducible miss. The dashed line marks *α*. (b) Median number of candidate pairs per reference pair (log scale). Shaded families have *n* < 30 and are excluded from aggregate statistics.

**TABLE I.** Leave-One-Family-Out Results AT *α* = 0.1, Full Target.

|  |  | RNAfold |  |  | MXfold2 |  |  |
| Family | *n* | FNR [95% CI] | Irr. | Size | FNR [95% CI] | Irr. | Size |
|---|---|---|---|---|---|---|---|
| 5S rRNA | 911 | 0.027 [0.014, 0.044] | 0.018 | 8.37 | 0.015 [0.011, 0.021] | 0.008 | 4.08 |
| tRNA | 362 | 0.019 [0.011, 0.031] | 0.006 | 5.81 | 0.008 [0.004, 0.013] | 0.002 | 2.46 |
| SRP RNA | 329 | 0.160 [0.137, 0.188] | 0.098 | 3.29 | 0.159 [0.140, 0.185] | 0.087 | 2.36 |
| RNase P RNA | 260 | 0.154 [0.137, 0.173] | 0.076 | 5.48 | 0.197 [0.180, 0.214] | 0.099 | 2.23 |
| tmRNA | 161 | 0.261 [0.234, 0.293] | 0.128 | 6.49 | 0.305 [0.286, 0.325] | 0.135 | 2.14 |
| Group I intron | 61 | 0.157 [0.115, 0.200] | 0.074 | 7.27 | 0.231 [0.182, 0.284] | 0.106 | 3.19 |
| *Telomerase RNA* | 24 | 0.195 [0.149, 0.256] | 0.136 | 7.68 | 0.213 [0.161, 0.282] | 0.144 | 4.26 |
| *16S rRNA* | 10 | 0.209 [0.092, 0.329] | 0.087 | 11.75 | 0.256 [0.141, 0.373] | 0.123 | 4.45 |
| *Group II intron* | 10 | 0.304 [0.239, 0.370] | 0.138 | 14.68 | 0.399 [0.357, 0.448] | 0.205 | 5.15 |
| *23S rRNA* | 7 | 0.027 [0.015, 0.046] | 0.006 | 5.99 | 0.069 [0.026, 0.111] | 0.010 | 2.65 |

FNR: mean and 95% interval over 200 resamples; Irr.: irreducible miss; Size: median candidates per reference pair. Families below the rule have *n* < 30.

The violations did not disappear at a looser level. At *α* = 0.2, four families still violated the guarantee for both models, and the worst FNR rose to 0.469 (MXfold2) and 0.394 (RNAfold) (Table II). At *α* = 0.05, about one third of test sequences received the trivial set. MXfold2 produced tighter sets than RNAfold (2.41 vs. 6.15 candidates per reference pair at *α* = 0.1) but a larger mean excess (0.082 vs. 0.055).

**TABLE II.**
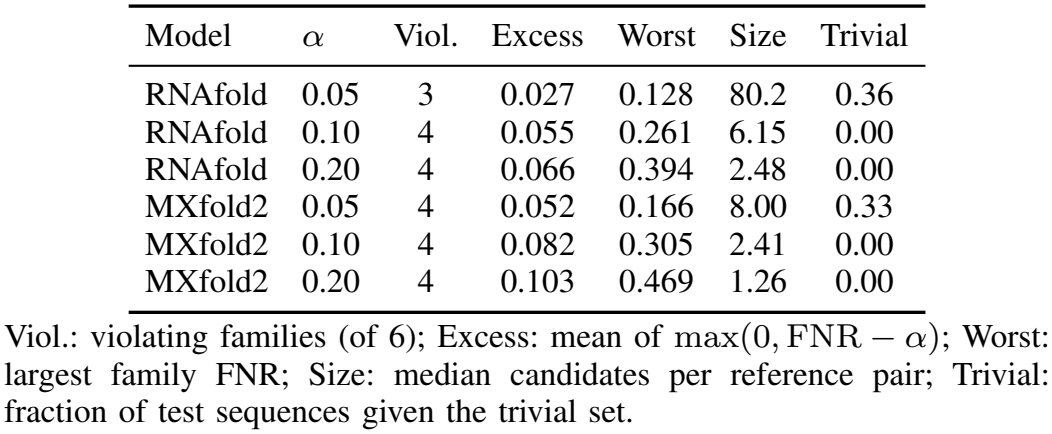
Summary Over the Six Families With *n* ≥ 30 (Full Target)

| Model | *α* | Viol. | Excess | Worst | Size | Trivial |
|---|---|---|---|---|---|---|
| RNAfold | 0.05 | 3 | 0.027 | 0.128 | 80.2 | 0.36 |
| RNAfold | 0.10 | 4 | 0.055 | 0.261 | 6.15 | 0.00 |
| RNAfold | 0.20 | 4 | 0.066 | 0.394 | 2.48 | 0.00 |
| MXfold2 | 0.05 | 4 | 0.052 | 0.166 | 8.00 | 0.33 |
| MXfold2 | 0.10 | 4 | 0.082 | 0.305 | 2.41 | 0.00 |
| MXfold2 | 0.20 | 4 | 0.103 | 0.469 | 1.26 | 0.00 |

Viol.: violating families (of 6); Excess: mean of max(0, FNR − *α*); Worst: largest family FNR; Size: median candidates per reference pair; Trivial: fraction of test sequences given the trivial set.

### C. Training-Set Leakage Conceals Part of the Violation

Averaged over all ten families, the mean coverage excess of MXfold2 at *α* = 0.1 was 0.075 on the unfiltered set and 0.106 after removing sequences with ≥ 80% identity to TrainSetA/B. Every hard family worsened (RNase P 0.164 *→* 0.197; SRP 0.136 *→* 0.159; group I intron 0.188 *→* 0.231; tmRNA 0.273 *→* 0.305).

### D. Robustness to Pseudoknots and to the Probability Floor

Restricting the target to pseudoknot-free pairs did not remove the violations (MXfold2: 7 of 10 families at *α* = 0.1), although tmRNA improved (0.305 *→* 0.213) (Fig. S2, Table S2). With a common floor of 0.01, all MXfold2 results and all RNAfold results at *α* = 0.2 were unchanged; at *α* ≤ 0.1 RNAfold reverted to trivial sets for every test sequence, because 16.7% of its reference pairs (13.9% per sequence on average) receive *p* < 0.01, so the irreducible miss alone exceeds *α* (Table S4).

### E. Difficulty-Stratified CRC Improves the Trade-Off but Does Not Restore the Guarantee

Since *α* only tunes the procedure, a comparison at equal *α* says little about which method is better. We compared methods along the trade-off between mean coverage excess and set size, over *α* = 0.10–0.30 (Fig. 2). Stratifying by length *×* entropy shifted the whole curve downward for both models and, at matched or smaller set size, roughly halved the excess. For MXfold2 it reached an excess of 0.042 with 1.62 candidates per reference pair (*α* = 0.2), whereas standard CRC gave 0.081 with 2.41 candidates (*α* = 0.1). For RNAfold the corresponding values were 0.030 with 3.58 candidates and 0.055 with 6.14 (Table III). Stratifying by length alone gave intermediate gains; entropy alone helped MXfold2 but not RNAfold.

**Fig. 2.**
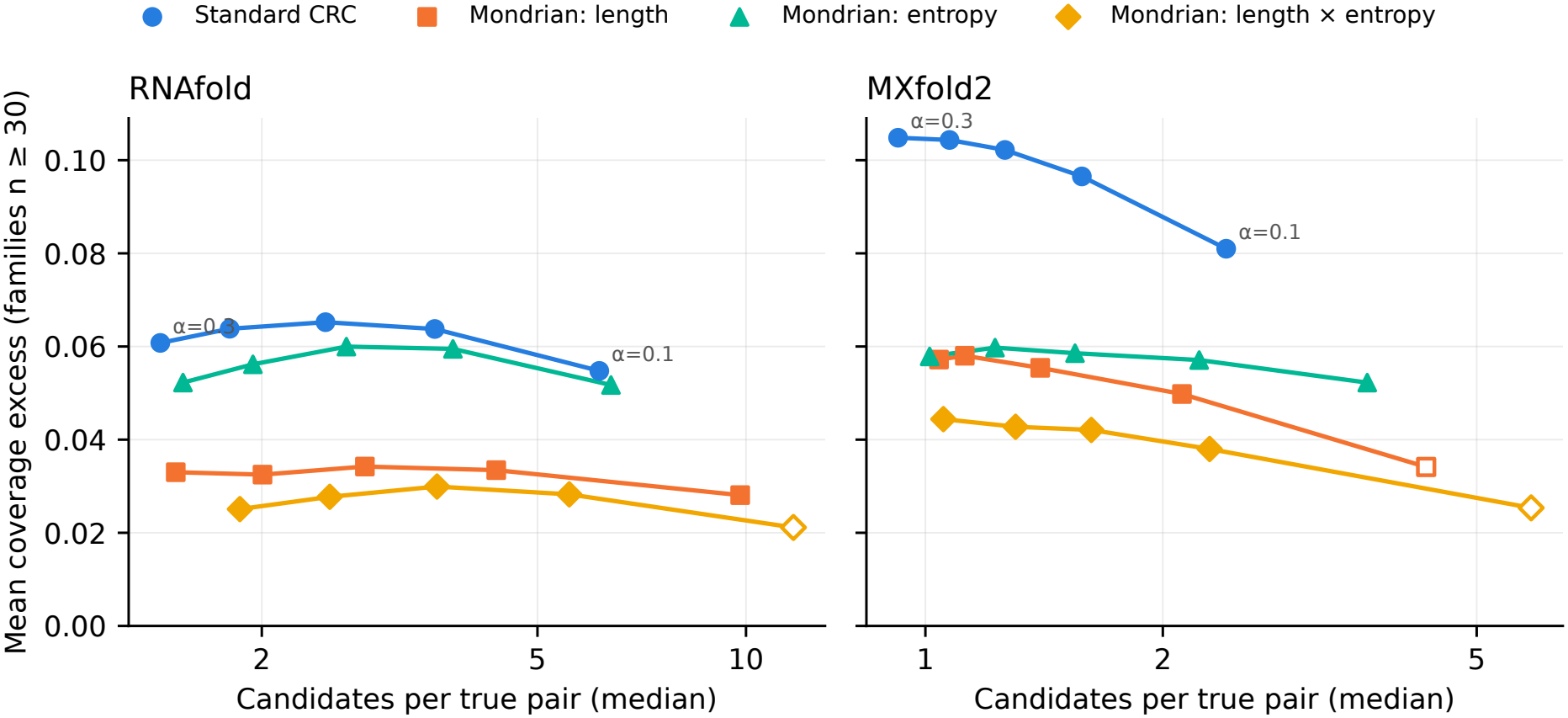
Trade-off between mean coverage excess and set size for four calibration strategies under leave-one-family-out evaluation (full target). Each point is one value of *α* (0.10–0.30); x-axis: median candidates per reference pair (log scale); y-axis: mean of max(0, FNR − *α*) over the six families with *n* ≥ 30. Lower-left is better. Hollow points: more than 5% of test sequences received the trivial set.

**TABLE III.** Calibration Strategies on Archiveii, Leave-one-Family-Out, Six Families With *n* ≥ 30 (Full Target)

| Model | Method | *α* | Viol. | Excess | Size | Trivial |
|---|---|---|---|---|---|---|
| RNAfold | Standard | 0.10 | 4 | 0.055 | 6.14 | 0.00 |
|  | Length | 0.10 | 3 | 0.028 | 9.81 | 0.01 |
|  | Entropy | 0.10 | 4 | 0.052 | 6.38 | 0.00 |
|  | Len. × ent. | 0.10 | 2 | 0.021 | 11.71 | 0.09 |
|  | Standard | 0.20 | 4 | 0.065 | 2.47 | 0.00 |
|  | Length | 0.20 | 2 | 0.034 | 2.82 | 0.00 |
|  | Entropy | 0.20 | 4 | 0.060 | 2.65 | 0.00 |
|  | Len. × ent. | 0.20 | 1 | 0.030 | 3.58 | 0.00 |
| MXfold2 | Standard | 0.10 | 4 | 0.081 | 2.41 | 0.00 |
|  | Length | 0.10 | 3 | 0.034 | 4.31 | 0.08 |
|  | Entropy | 0.10 | 4 | 0.052 | 3.63 | 0.04 |
|  | Len. × ent. | 0.10 | 2 | 0.025 | 5.86 | 0.26 |
|  | Standard | 0.20 | 4 | 0.102 | 1.26 | 0.00 |
|  | Length | 0.20 | 3 | 0.055 | 1.40 | 0.00 |
|  | Entropy | 0.20 | 4 | 0.059 | 1.55 | 0.00 |
|  | Len. × ent. | 0.20 | 3 | 0.042 | 1.62 | 0.00 |

Columns as in Table II; 100 repetitions per configuration.

The improvement did not restore the guarantee. Even the best configuration left two or three of the six families above *α*, with a worst-case FNR of 0.35 at *α* = 0.2 for both models. At *α* = 0.1, length *×* entropy stratification gave 25% of MXfold2 test sequences the trivial set.

### F. External Validation on 43 Newer Rfam Families

Within bpRNA-new, exchangeable splits again attained the target (realized FNR 0.099 for both models at *α* = 0.1), and only 3.1% (RNAfold) and 4.2% (MXfold2) of reference pairs lay below the probability floor.

When thresholds calibrated on ArchiveII were applied to bpRNA-new, 16 of the 43 families with *n* ≥ 30 violated the guarantee for MXfold2 and 7 for RNAfold at *α* = 0.1 (Table IV, Fig. 3a). For MXfold2 the guarantee failed even on average: the realized FNR over all bpRNA-new sequences was 0.126 [0.117, 0.136] at *α* = 0.1 and 0.255 [0.243, 0.266] at *α* = 0.2, whereas RNAfold stayed below the target on average (0.080 and 0.151). At *α* = 0.2, 21 (MXfold2) and 9 (RNAfold) families violated it, with family-level FNR up to 0.554. The failures were nested: all seven families that violated the guarantee for RNAfold also violated it for MXfold2, which failed on nine further families, and the families with the highest FNR were largely the same for both models. At *α* = 0.1 the two models gave sets of similar size on bpRNA-new under exchangeable splits (4.47 and 4.60 candidates per reference pair), unlike on ArchiveII (2.41 and 6.15).

**Fig. 3.**
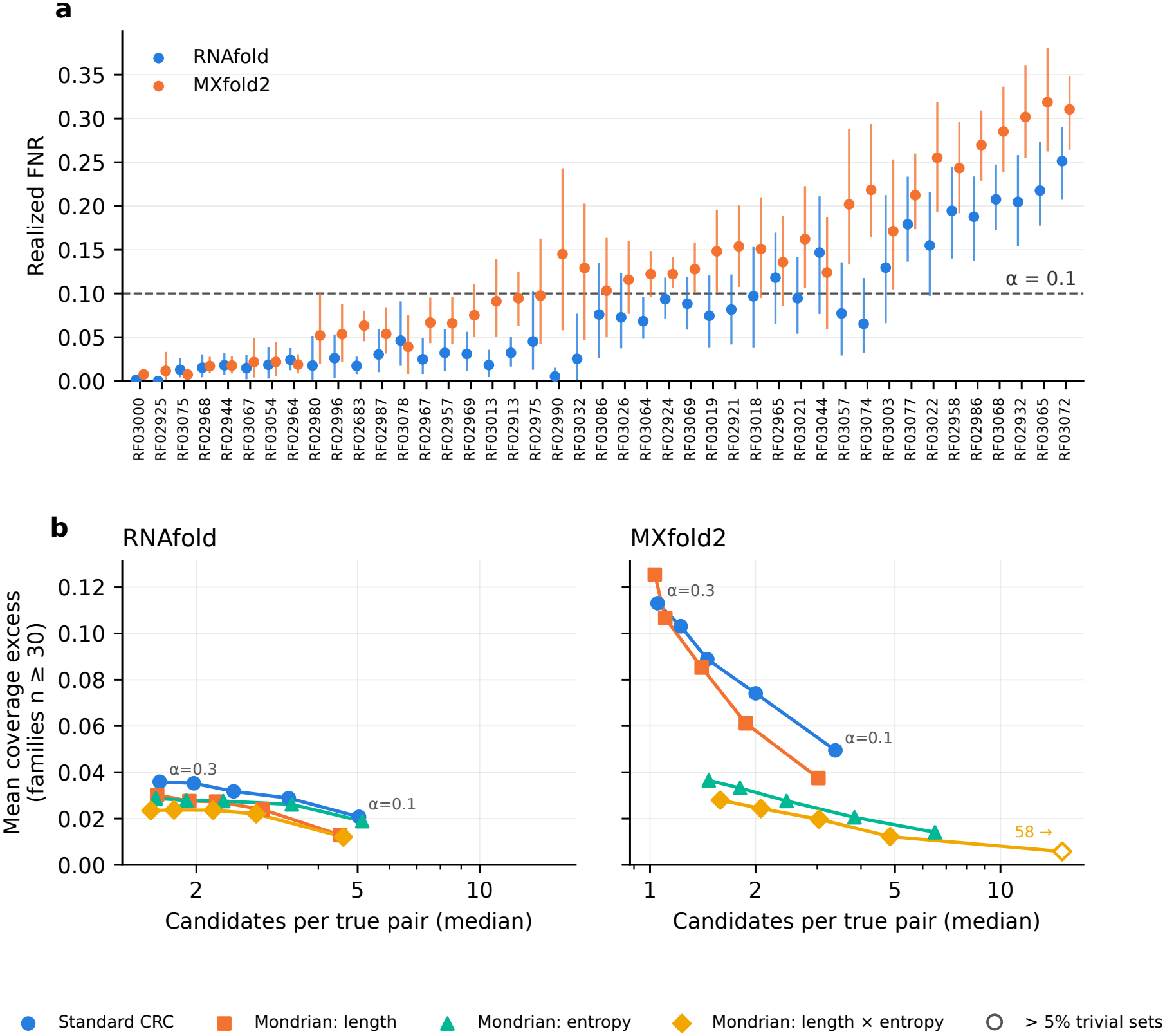
CRC calibrated on ArchiveII and applied to bpRNA-new. (a) Realized FNR of the 43 families with *n* ≥ 30 at *α* = 0.1 (standard CRC), sorted by mean FNR; points are means over 200 resamples and bars are 95% intervals. (b) Trade-off between mean coverage excess and set size for four calibration strategies, *α* = 0.10–0.30. Hollow points: more than 5% of test sequences received the trivial set; points beyond the axis are drawn at its edge with their value.

**TABLE IV.** CRC ON BPRNA-NEW, 43 Families With *n* ≥ 30 (Standard CRC)

| Protocol | Model | α | Viol. | Excess | Worst | Size | Overall |
|---|---|---|---|---|---|---|---|
| ArchiveII → bpRNA-new | RNAfold | 0.10 | 7 | 0.021 | 0.251 | 5.04 | 0.080 |
|  |  | 0.20 | 9 | 0.032 | 0.460 | 2.47 | 0.151 |
|  | MXfold2 | 0.10 | 16 | 0.049 | 0.319 | 3.38 | 0.126 |
|  |  | 0.20 | 21 | 0.089 | 0.554 | 1.46 | 0.255 |
| Within bpRNA-new | RNAfold | 0.10 | 10 | 0.035 | 0.328 | 3.98 | – |
|  |  | 0.20 | 13 | 0.060 | 0.579 | 1.83 | – |
|  | MXfold2 | 0.10 | 10 | 0.031 | 0.269 | 4.22 | – |
|  |  | 0.20 | 12 | 0.050 | 0.460 | 1.90 | – |

Viol.: violating families (of 43); Excess: mean of max(0, FNR − α); Worst: largest family FNR; Size: median candidates per reference pair; Overall: realized FNR over all 5367 sequences. Pseudoknot-free ArchiveII target for calibration.

Leaving one family out within bpRNA-new, so that calibration and test data came from the same source, gave a more uniform picture: 10 of 43 families violated the guarantee for each model at *α* = 0.1, and 12 (MXfold2) and 13 (RNAfold) at *α* = 0.2. Compared with this within-dataset shift, calibrating on ArchiveII made MXfold2 worse (mean excess 0.049 vs. 0.031) and RNAfold better (0.021 vs. 0.035). With families of *n* ≥ 10 the share of violating families was lower (Table S6), as expected from the wider intervals of small families, but the pattern was unchanged.

Difficulty-stratified calibration again improved the cross-dataset trade-off (Fig. 3b). For MXfold2, length *×* entropy stratification at *α* = 0.2 gave 3.04 candidates per reference pair with a mean excess of 0.020 and five violating families, whereas standard CRC at *α* = 0.1 gave 3.38 candidates, an excess of 0.049 and 16 violating families. For RNAfold the gain was smaller (at *α* = 0.2: excess 0.024 vs. 0.032, six vs. nine families, at a smaller set size). Entropy carried most of the gain for MXfold2; length strata helped little, because the ArchiveII length tertiles (117 and 123 nt) are set by the abundant 5S rRNA, so that 67% of bpRNA-new sequences fell into the shortest stratum. Quantile-based strata thus inherit the family composition of the calibration set. Within bpRNA-new, stratification lowered the mean excess by 35–45% but rarely the number of violating families (MXfold2 at *α* = 0.1: 10 to 5; otherwise unchanged or higher).

### G. Model Uncertainty Is More Informative for MXfold2 Than for RNAfold

Per-sequence FNR correlated with mean pairing entropy for MXfold2 (Spearman *ρ* = 0.51) but not for RNAfold (*ρ* = 0.05; *n* = 2134). Length correlated with error for both (*ρ* = 0.51 and 0.46). On bpRNA-new the corresponding correlations were 0.41 (entropy) and 0.36 (length) for MXfold2, and 0.19 and 0.30 for RNAfold. SRP RNA shows where stratification by uncertainty fails. It had the lowest mean pairing entropy of all families under RNAfold (0.40) and the second lowest under MXfold2 (0.71, after tRNA), so its sequences fell mostly into low-difficulty strata. At *α* = 0.1 it violated the guarantee under all eight configurations (two models *×* four methods; FNR 0.138–0.165), and stratification reduced its FNR by at most 0.023.

## VI. Discussion

A conformal guarantee calibrated on known RNA families did not carry over to new ones. Under random splits CRC delivered the promised false negative rate for both predictors, but four of the six well-sampled ArchiveII families exceeded it when held out, and the worst missed up to three times more pairs than promised. On bpRNA-new, 16–37% of the 43 families exceeded the target at *α* = 0.1, whether thresholds came from ArchiveII or from other bpRNA-new families, and for MXfold2 the guarantee failed even on average. Because the same families failed for both models, difficulty seems to be mainly a property of the family. Uncertainty benchmarks should therefore report results per family, as accuracy benchmarks now do [7]–[10].

A looser *α* did not help, and tight values of *α* were reached only with trivial sets. For the two single-sequence predictors studied here, we found no level at which base-pair sets were both small and reliable on unseen families. The homology filter also mattered. Leakage is usually discussed as a source of inflated accuracy [8]; in our data it also inflated apparent reliability. Calibration studies of trained predictors should therefore filter evaluation data against the predictor’s training set.

The excess miss rate had two parts of similar size. One consists of reference pairs that the predictor reports with essentially zero probability. No recalibration can recover these, and how large this part is depends on how far down a tool reports probabilities. The other part is a threshold that is miscalibrated for the new family, and this is the part that stratified calibration can reduce. It did so when the difficulty score was related to error and when each stratum’s irreducible miss was below *α*. It did not help for SRP RNA, whose sequences have low pairing entropy and are nevertheless predicted poorly. Any recalibration based on the model’s own scores will share this blind spot.

The two predictors behaved differently. On ArchiveII, MXfold2 produced sets two to three times smaller than RNAfold and its entropy tracked its errors, yet its violations were larger. On bpRNA-new the difference in set size disappeared, and calibrating on another dataset made MXfold2 worse but RNAfold better. Smaller sets are therefore not evidence of more reliable probabilities, and the probabilities of the deep model appear more sensitive to the source of the calibration data.

### Practical implications

For users who select base pairs for experimental testing, three points follow. A conformal level *α* can be taken at face value only for RNAs from families that are well represented in the calibration data; for other RNAs the realized miss rate is likely to be higher. Calibration data should exclude homologues of the predictor’s training set. For families known to be difficult, stratified calibration at a looser *α* gave smaller excess than standard CRC at a tight *α* for the same set size.

### Limitations

After leakage filtering only six ArchiveII families had at least 30 sequences. bpRNA-new adds 43 families, but its sequences are short and contain no pseudoknots. We studied two predictors, and the strata were fixed in advance rather than tuned, so better stratifications may exist. Mondrian calibration has no guarantee under family shift [12], so our results for it are empirical, and we did not evaluate covariate-shift weighting [18]. Further deep predictors [4], [5] and difficulty scores that capture confident errors are the obvious next steps.

## VII. Conclusion

Conformal risk control converts base-pair probabilities into base-pair sets with a guaranteed false negative rate, but the guarantee held only when test RNAs resembled the calibration data. On held-out ArchiveII families and on newer Rfam families it failed for a substantial share of families, and homology between evaluation and training data concealed part of the failure. Stratified calibration reduced the excess without removing it. We recommend that conformal results for RNA structure be reported per family, that evaluation data be filtered against the predictor’s training set, and that tight values of *α* be regarded as unattainable without trivial sets for current single-sequence predictors.

## Data and Code Availability

ArchiveII is available from Hugging Face (`multimolecule/archiveii`); the MXfold2 training data and bpRNA-new from Zenodo (https://doi.org/10.5281/zenodo.4430150). Code and filtered sequence identifiers are available at https://github.com/duybinh3004/rna-conformal-ss and archived at Zenodo (https://doi.org/10.5281/zenodo.24744308); the stored base-pair probability matrices are archived at Zenodo (https://doi.org/10.5281/zenodo.24744511).

## Acknowledgments

The author thanks The University of Danang, University of Science and Education, and its Faculty of Mathematics and Information Technology for their support of this work, and his colleagues for helpful discussions. This research received no specific funding.

During this work the author used Claude (Anthropic), a large language model, (i) to write and debug the Python analysis code, which the author ran and checked; (ii) to search and summarise the literature, with every reference verified by the author against the original source; and (iii) to draft and edit text in all sections of the manuscript and the Supplementary Material and to format them in L^A^TEX. The author reviewed, revised and verified all AI-generated content, including every reported number against the analysis outputs, and takes full responsibility for the content of this article.

---

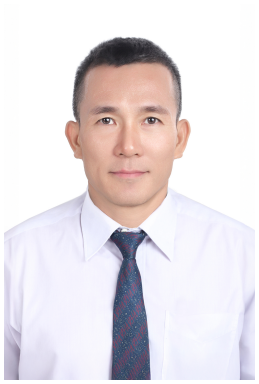

**Binh Duy Doan** received the B.S. degree in informatics from the University of Education, Hue University, Vietnam, in 1998, and the M.S. and Ph.D. degrees in computer science from The University of Danang, University of Science and Technology, Da Nang, Vietnam, in 2009 and 2022, respectively. Since 1998 he has been a Lecturer with The University of Danang, University of Science and Education, where he is currently the Head of the Information Technology program in the Faculty of Mathematics and Information Technology. His research interests include RNA secondary structure prediction and other problems in bioinformatics, artificial intelligence, the Internet of Things and information security.

