## Supplementary Material for "Conformal Guarantees for RNA Secondary Structure Prediction Break Under Family-Level Distribution Shift"

Binh Duy Doan

### S1. Removal of Training-Set Homologues

TABLE S1
Sequences per Family Before and After CD-HIT-EST-2D Filtering Against TrainSetA/B

| Family | Before filtering | After (80%) | After (90%) |
| --- | ---: | ---: | ---: |
| 5S rRNA | 1283 | 911 | 1132 |
| tRNA | 557 | 362 | 411 |
| SRP RNA | 928 | 329 | 453 |
| RNase P RNA | 454 | 260 | 342 |
| tmRNA | 462 | 161 | 180 |
| Group I intron | 98 | 61 | 63 |
| Telomerase RNA | 37 | 24 | 36 |
| 16S rRNA (domains) | 90 | 10 | 13 |
| Group II intron | 11 | 10 | 10 |
| 23S rRNA (domains) | 30 | 7 | 14 |
| Total | 3950 | 2135 | 2654 |

The 90% threshold removed 1296 sequences; the main analysis uses the stricter 80% threshold.

### S2. Calibration of Base-Pair Probabilities

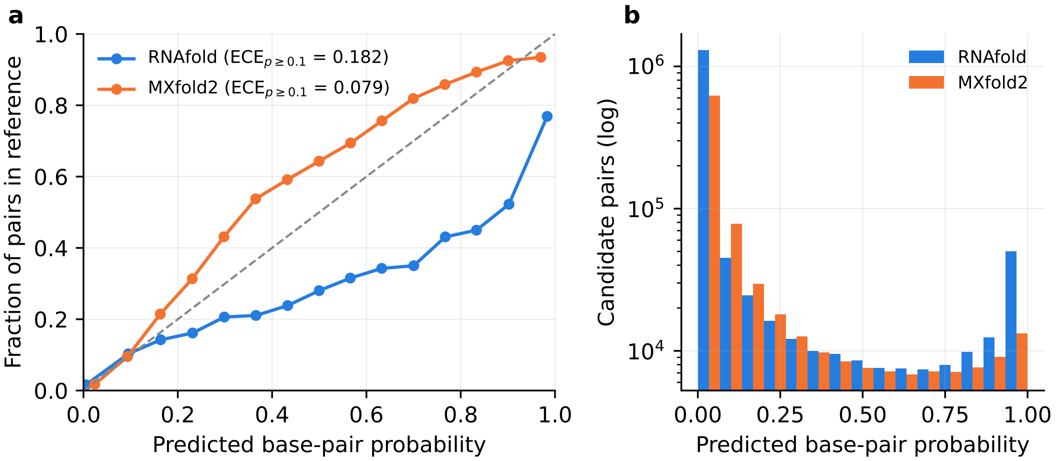


Fig. S1. Calibration of base-pair probabilities on ArchiveII after removal of training homologues. (a) Reliability diagram: candidate pairs from all sequences pooled into 15 equal-width bins; the dashed line marks perfect calibration. RNAfold is overconfident and MXfold2 underconfident. (b) Number of candidate pairs per bin (log scale).

ECE over all candidate pairs was 0.034 (RNAfold) and 0.021 (MXfold2); restricted to $p \geq 0.1$ it was 0.182 and 0.079 (1 528 039 and 846 027 candidate pairs). Brier scores (0.044 and 0.052) are not comparable between the tools because their candidate sets differ: RNAfold reports pairs down to $p = 10^{-4}$, which adds many near-zero negatives (6.6% vs. 11.9% true pairs among candidates).

### S3. Pseudoknot-Free Target

Violating families (of 6) at $\alpha = 0.05/0.10/0.20$: RNAfold 2/4/4, MXfold2 4/4/4; worst FNR at $\alpha = 0.1$: 0.210 and 0.229.

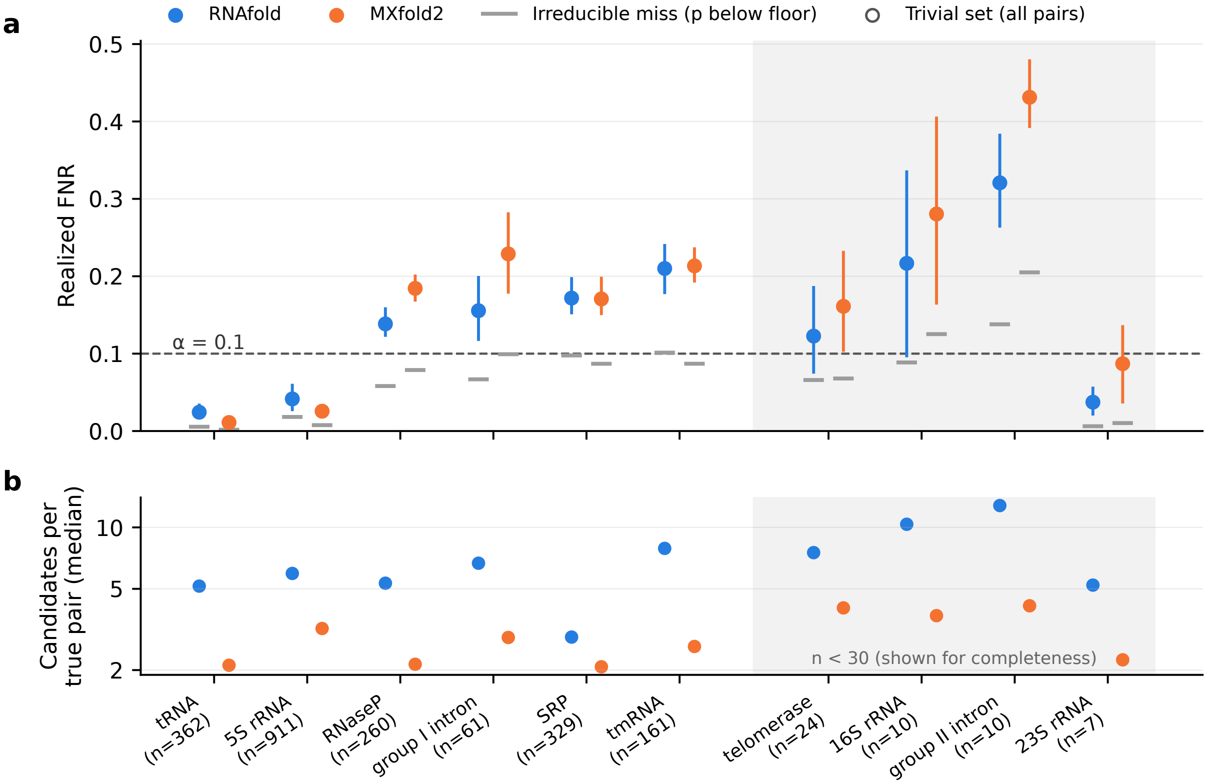



Fig. S2. As Fig. 1 of the main text, for the pseudoknot-free target.

TABLE S2
Leave-One-Family-Out Results at $\alpha = 0.1$, Pseudoknot-Free Target (ArchiveII After Filtering)

| | | RNAfold | | | MXfold2 | | |
|---|---|---|---|---|---|---|---|
| Family | $n$ | FNR [95% CI] | Irr. | Size | FNR [95% CI] | Irr. | Size |
| 5S rRNA | 911 | 0.041 [0.026, 0.061] | 0.018 | 5.95 | 0.026 [0.019, 0.034] | 0.008 | 3.20 |
| tRNA | 362 | 0.024 [0.016, 0.035] | 0.006 | 5.16 | 0.011 [0.006, 0.017] | 0.002 | 2.11 |
| SRP RNA | 329 | 0.172 [0.151, 0.199] | 0.098 | 2.90 | 0.171 [0.150, 0.199] | 0.087 | 2.08 |
| RNase P RNA | 260 | 0.138 [0.122, 0.160] | 0.058 | 5.33 | 0.184 [0.167, 0.202] | 0.079 | 2.14 |
| tmRNA | 161 | 0.210 [0.177, 0.242] | 0.101 | 7.89 | 0.213 [0.192, 0.237] | 0.087 | 2.61 |
| Group I intron | 61 | 0.156 [0.116, 0.200] | 0.067 | 6.68 | 0.229 [0.178, 0.283] | 0.099 | 2.89 |
| *Telomerase RNA* | 24 | 0.123 [0.074, 0.187] | 0.066 | 7.52 | 0.161 [0.102, 0.233] | 0.068 | 4.03 |
| *Group II intron* | 10 | 0.321 [0.263, 0.384] | 0.138 | 12.79 | 0.431 [0.392, 0.480] | 0.205 | 4.13 |
| *16S rRNA* | 9 | 0.217 [0.095, 0.337] | 0.089 | 10.36 | 0.280 [0.163, 0.406] | 0.125 | 3.70 |
| *23S rRNA* | 7 | 0.037 [0.020, 0.057] | 0.006 | 5.22 | 0.087 [0.036, 0.137] | 0.010 | 2.25 |

Columns as in Table I of the main text. One 16S rRNA sequence has no pseudoknot-free reference pairs and is excluded.

### S4. Pseudoknot-Free Trade-Off on ArchiveII

### S5. Common Probability Floor of 0.01

### S6. Difficulty Scores and Error

### S7. bpRNA-new: Sensitivity Analyses

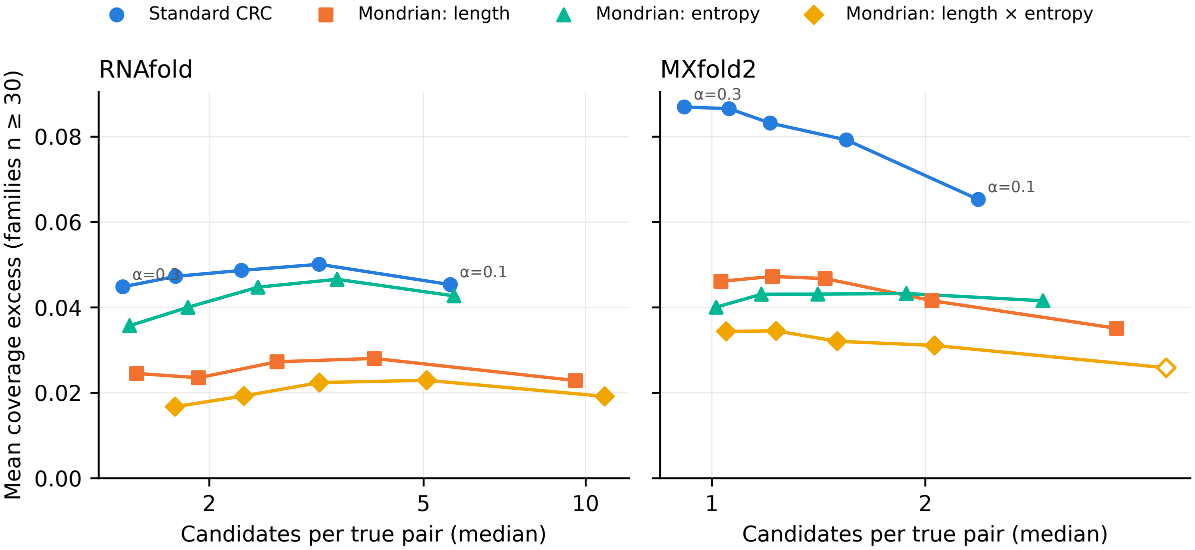


Fig. S3. As Fig. 2 of the main text, for the pseudoknot-free target. The full-target values at $\alpha = 0.1$ and 0.2 are in Table III of the main text.

TABLE S4
Leave-One-Family-Out Summary With Each Tool's Native Floor and With a Common Floor of 0.01 (Full Target, Six Families With $n \geq 30$)

| Floor | Model | $\alpha$ | Violating (of 6) | Mean excess | Worst FNR | Size | Trivial share |
| --- | --- | --- | --- | --- | --- | --- | --- |
| Native | RNAfold | 0.05 | 3 | 0.027 | 0.128 | 80.21 | 0.36 |
| | | 0.10 | 4 | 0.055 | 0.261 | 6.15 | 0.00 |
| | | 0.20 | 4 | 0.066 | 0.394 | 2.48 | 0.00 |
| | MXfold2 | 0.05 | 4 | 0.052 | 0.166 | 8.00 | 0.33 |
| | | 0.10 | 4 | 0.082 | 0.305 | 2.41 | 0.00 |
| | | 0.20 | 4 | 0.103 | 0.469 | 1.26 | 0.00 |
| Common 0.01 | RNAfold | 0.05 | 0 | 0.000 | 0.000 | 395.30 | 1.00 |
| | | 0.10 | 0 | 0.000 | 0.000 | 395.30 | 1.00 |
| | | 0.20 | 4 | 0.066 | 0.394 | 2.48 | 0.00 |
| | MXfold2 | 0.05 | 4 | 0.052 | 0.166 | 8.00 | 0.33 |
| | | 0.10 | 4 | 0.082 | 0.305 | 2.41 | 0.00 |
| | | 0.20 | 4 | 0.103 | 0.469 | 1.26 | 0.00 |

Native floors: $10^{-4}$ (RNAfold), 0.01 (MXfold2). With the common floor, RNAfold received the trivial set for every test sequence at $\alpha \leq 0.1$, so its zero violations are not informative.

TABLE S3
Spearman Correlation Between Difficulty Scores and Per-Sequence FNR ($\alpha = 0.1$, $n = 2134$)

| Target | Model | Pairing entropy | Length |
| --- | --- | --- | --- |
| Full | RNAfold | 0.05 | 0.46 |
| Full | MXfold2 | 0.51 | 0.51 |
| Pseudoknot-free | RNAfold | 0.05 | 0.40 |
| Pseudoknot-free | MXfold2 | 0.52 | 0.45 |

TABLE S5
BPRNA-NEW PER-FAMILY RESULTS: CRC CALIBRATED ON ARCHIVEII (PSEUDOKNOT-FREE TARGET), $\alpha = 0.1$, 43 FAMILIES WITH $n \geq 30$

| Rfam acc. | Rfam ID | $n$ | RNAfold FNR [95% CI] | MXfold2 FNR [95% CI] |
| --- | --- | --- | --- | --- |
| RF03072 | raiA | 65 | 0.251 [0.207, 0.290]* | 0.310 [0.264, 0.349]* |
| RF03065 | IS605-orfB-I | 31 | 0.218 [0.178, 0.273]* | 0.319 [0.262, 0.381]* |
| RF02932 | Betaproteobacteria-1 | 57 | 0.205 [0.155, 0.258]* | 0.302 [0.255, 0.361]* |
| RF03068 | RT-3 | 37 | 0.208 [0.173, 0.247]* | 0.285 [0.239, 0.336]* |
| RF02986 | FuFi-1 | 52 | 0.188 [0.137, 0.234]* | 0.270 [0.229, 0.309]* |
| RF02958 | drum | 88 | 0.194 [0.140, 0.244]* | 0.243 [0.192, 0.296]* |
| RF03022 | Phage DGR | 35 | 0.155 [0.097, 0.216] | 0.255 [0.193, 0.319]* |
| RF03077 | RT-2 | 68 | 0.179 [0.136, 0.234]* | 0.212 [0.174, 0.260]* |
| RF03003 | GP20-b | 57 | 0.130 [0.066, 0.212] | 0.171 [0.105, 0.253]* |
| RF03074 | Rhodo-rpoB | 85 | 0.065 [0.032, 0.118] | 0.218 [0.164, 0.294]* |
| RF03057 | nhaA-I | 63 | 0.077 [0.029, 0.136] | 0.202 [0.134, 0.288]* |
| RF03044 | Proteo-phage-1 | 32 | 0.147 [0.077, 0.211] | 0.124 [0.059, 0.187] |
| RF03021 | RT-18 | 35 | 0.095 [0.054, 0.141] | 0.162 [0.107, 0.223]* |
| RF02965 | CyVA-1 | 60 | 0.118 [0.065, 0.170] | 0.136 [0.086, 0.189] |
| RF03018 | RT-15 | 31 | 0.097 [0.038, 0.153] | 0.151 [0.095, 0.210] |
| RF02921 | RT-14 | 43 | 0.082 [0.042, 0.122] | 0.154 [0.107, 0.201]* |
| RF03019 | RT-16 | 58 | 0.074 [0.038, 0.121] | 0.148 [0.100, 0.195]* |
| RF03069 | malK-I | 105 | 0.088 [0.059, 0.119] | 0.128 [0.101, 0.158]* |
| RF02924 | skipping-rope | 229 | 0.093 [0.071, 0.118] | 0.122 [0.106, 0.141]* |
| RF03064 | RAGATH-18 | 163 | 0.068 [0.048, 0.096] | 0.122 [0.096, 0.148] |
| RF03026 | RT-5 | 37 | 0.073 [0.037, 0.123] | 0.116 [0.077, 0.160] |
| RF03086 | chrB-b | 58 | 0.076 [0.027, 0.135] | 0.103 [0.050, 0.164] |
| RF03032 | narK | 39 | 0.025 [0.000, 0.077] | 0.129 [0.047, 0.203] |
| RF02990 | gut-2 | 36 | 0.005 [0.000, 0.015] | 0.145 [0.058, 0.243] |
| RF02975 | DUF3800-XI | 39 | 0.045 [0.013, 0.102] | 0.098 [0.043, 0.163] |
| RF02913 | pemK | 121 | 0.032 [0.017, 0.050] | 0.095 [0.063, 0.125] |
| RF03013 | nadA | 59 | 0.018 [0.004, 0.036] | 0.091 [0.050, 0.139] |
| RF02969 | DUF3800-I | 73 | 0.031 [0.012, 0.056] | 0.075 [0.050, 0.111] |
| RF02957 | EFASI | 35 | 0.032 [0.012, 0.059] | 0.066 [0.042, 0.096] |
| RF02967 | DUF3800-VII | 53 | 0.025 [0.008, 0.049] | 0.067 [0.043, 0.095] |
| RF03078 | chrB-a | 49 | 0.046 [0.017, 0.091] | 0.039 [0.008, 0.075] |
| RF02987 | GA-cis | 91 | 0.030 [0.010, 0.059] | 0.054 [0.031, 0.084] |
| RF02683 | NiCo | 40 | 0.017 [0.008, 0.028] | 0.063 [0.045, 0.080] |
| RF02996 | int-alpA | 54 | 0.026 [0.003, 0.053] | 0.054 [0.022, 0.088] |
| RF02980 | freshwater-2 | 31 | 0.018 [0.000, 0.052] | 0.052 [0.019, 0.101] |
| RF02964 | DUF3800-V | 35 | 0.024 [0.012, 0.038] | 0.019 [0.009, 0.031] |
| RF03054 | Xanthine | 77 | 0.019 [0.003, 0.038] | 0.022 [0.005, 0.045] |
| RF03067 | terC | 38 | 0.015 [0.002, 0.030] | 0.022 [0.004, 0.049] |
| RF02944 | c4-2 | 76 | 0.018 [0.007, 0.032] | 0.018 [0.009, 0.029] |
| RF02968 | DUF3800-IX | 112 | 0.015 [0.004, 0.030] | 0.017 [0.010, 0.028] |
| RF03075 | DUF3800-VIII | 86 | 0.013 [0.004, 0.026] | 0.007 [0.004, 0.012] |
| RF02925 | 6A | 36 | 0.000 [0.000, 0.000] | 0.012 [0.000, 0.033] |
| RF03000 | LOOT | 235 | 0.001 [0.000, 0.003] | 0.008 [0.004, 0.011] |

Sorted by mean FNR of the two models. *: violation (lower end of the 95% interval above $\alpha$). Every family that violates the guarantee for RNAfold also does so for MXfold2.

TABLE S6
BPRNA-NEW, STANDARD CRC: FAMILIES WITH $n \geq 10$, AND FULL ARCHIVEII TARGET FOR CALIBRATION

| Protocol | Families | Model | $\alpha$ | Violating | Share | Mean excess | Worst FNR | Size |
| --- | --- | --- | --- | --- | --- | --- | --- | --- |
| ArchiveII $\rightarrow$ bpRNA-new (pseudoknot-free target) | $n \geq 10$ (104) | RNAfold | 0.10 | 10 | 0.096 | 0.016 | 0.264 | 5.27 |
| | | | 0.20 | 15 | 0.144 | 0.025 | 0.460 | 2.52 |
| | | MXfold2 | 0.10 | 28 | 0.269 | 0.041 | 0.319 | 3.32 |
| | | | 0.20 | 38 | 0.365 | 0.082 | 0.705 | 1.49 |
| ArchiveII $\rightarrow$ bpRNA-new (full target) | $n \geq 30$ (43) | RNAfold | 0.10 | 7 | 0.163 | 0.016 | 0.222 | 5.69 |
| | | | 0.20 | 8 | 0.186 | 0.028 | 0.441 | 2.60 |
| | | MXfold2 | 0.10 | 11 | 0.256 | 0.037 | 0.287 | 3.89 |
| | | | 0.20 | 19 | 0.442 | 0.079 | 0.528 | 1.54 |
| Within bpRNA-new | $n \geq 10$ (104) | RNAfold | 0.10 | 14 | 0.135 | 0.028 | 0.328 | 4.04 |
| | | | 0.20 | 23 | 0.221 | 0.052 | 0.579 | 1.84 |
| | | MXfold2 | 0.10 | 20 | 0.192 | 0.026 | 0.272 | 4.22 |
| | | | 0.20 | 26 | 0.250 | 0.046 | 0.509 | 1.94 |

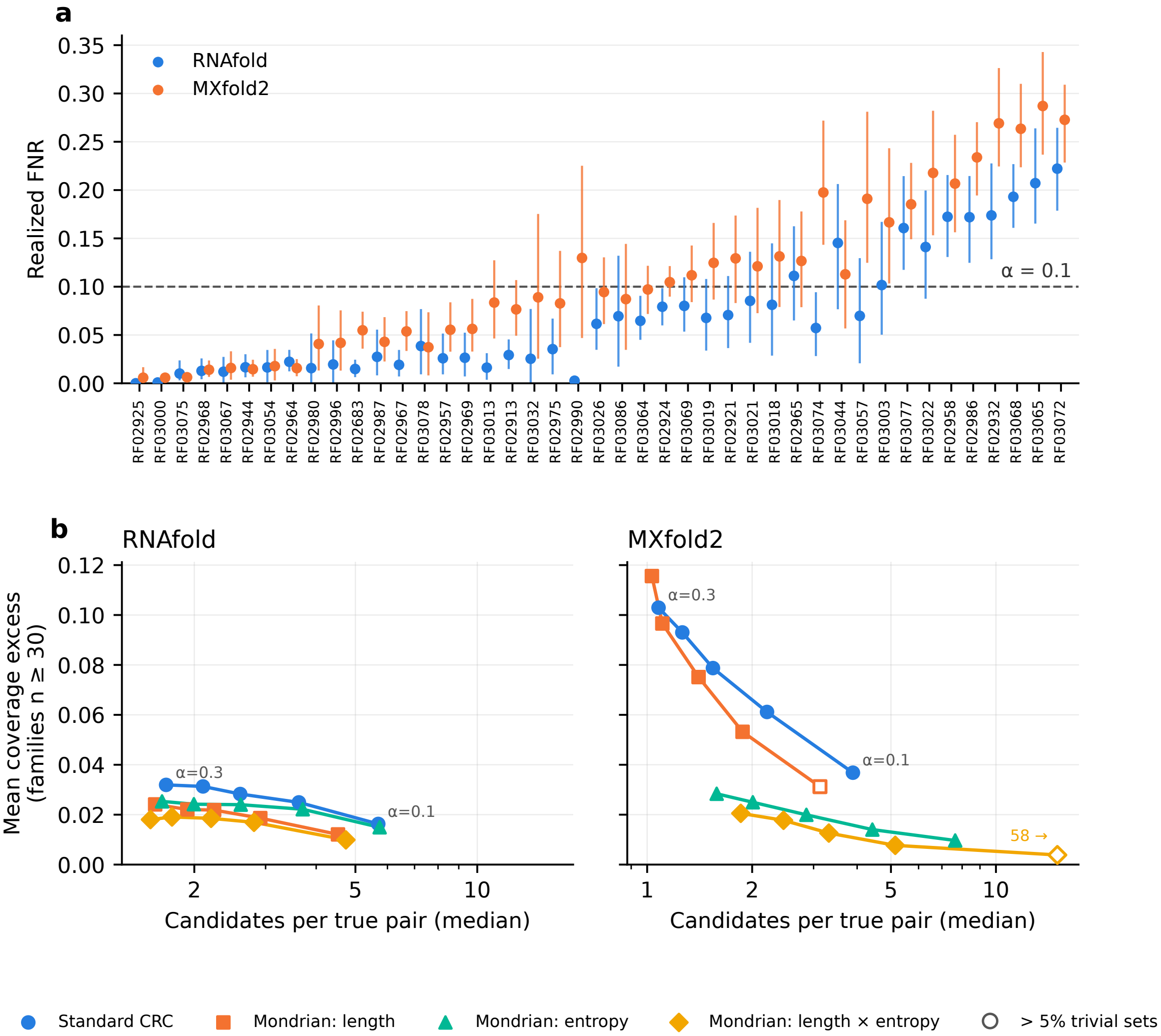


Fig. S4. As Fig. 3 of the main text, with the full ArchiveII target for calibration.
